# ldprio: coverage-aware LD pruning for low-coverage genomes

**DOI:** 10.64898/2026.12.20.775559

**Authors:** Mohamed A. Almarri, Marc Haber

**Affiliations:** Genome Center, General Department of Forensic Science and Criminology, Dubai Police GHQ, Dubai, UAE; College of Medicine, Mohamed Bin Rashid University of Medicine and Health Sciences, Dubai Health, Dubai, UAE; Cancer and Genomic Sciences, College of Medicine and Health, University of Birmingham Dubai, Dubai, UAE

## Abstract

Linkage disequilibrium (LD) pruning is a routine step before population genetic analyses that require relatively independent variants, such as model-based clustering and principal component analysis. Standard LD pruning using PLINK keeps one SNP of each correlated pair without accounting for the number of variants available in each sample, so low-coverage genomes, common in ancient DNA, can unnecessarily lose most of their data.

We present ldprio, a standalone tool that prioritises called sites in nominated low-coverage genomes during LD pruning while favouring the sparsest samples. Across 91 published ancient genomes (<5% SNP coverage), ldprio increased mean per-genome SNP retention 1.88-fold (up to 3.46-fold for the sparsest sample) relative to standard PLINK, while retaining 6.2–12.7% more overall SNPs across pruned panels with less residual LD. In downstream ADMIXTURE and PCA benchmarks across global, regional, and sub-regional cohorts, ldprio reduced ancestry and projection error by 18–32% (ADMIXTURE) and 44–46% (PCA) relative to standard PLINK, and by up to 43% and 51% in sparse genomes ( *≤* 10,000 sites). Together with an empirical scan that recommends physical pruning windows and flags long-range LD regions, ldprio provides fast, coverage-aware LD pruning that preserves informative data and improves ancestry inference for low-coverage genomes.

**Availability and implementation:** Rust source (MIT license) and binaries for Linux and macOS at https://github.com/malmarri/ldprio.

## 1 Introduction

Population genetic analyses routinely LD-prune their dataset before certain tests that require a relatively independent set of SNPs, such as principal component analysis (PCA; Patterson et al., 2006) or model-based clustering with ADMIXTURE (Alexander et al., 2009), usually with --indep-pairwise in PLINK (Purcell et al., 2007; Chang et al., 2015). Within each window, PLINK removes one SNP of every pair above a specified *r*^2^ threshold, keeping one with the higher minor allele frequency, without taking into account the genotype missingness of each sample. For high-coverage samples, most variant calls are available in the pruned callset; however, for low-coverage samples commonly found in ancient genomes, this can unnecessarily result in the loss of informative SNPs, which increases statistical noise in downstream ancestry estimates (Patterson et al., 2006; Joseph and Pe’er, 2019). For example, in the Allen Ancient DNA Resource (AADR v54.1; Mallick et al., 2024), 19.0% of ancient genome entries carry fewer than 50,000 autosomal SNPs on the commonly used Human Origins panel and 10.4% carry fewer than 20,000. Standard minor allele frequency filtering and LD pruning then discard ∼64% of sites.

PLINK2 recently introduced an additional option --indep-preferred, which prioritises a list of SNPs provided for LD pruning. However, this preference still does not take into account sample coverage: when two listed SNPs are in LD, it still keeps the one with the higher minor allele frequency. Moreover, when nominating more than a few samples, the combined SNP list can cover most of the panel and the list no longer discriminates.

Beyond sample coverage, LD decay and long-range LD blocks vary across populations, and standard pruning typically uses fixed SNP-count windows (e.g. 200 SNPs) which cover shorter genomic distances on denser panels. For example, standard datasets span panels from the ∼593k Human Origins array to the 1240k capture panel (which includes Human Origins sites) and the recent 2M panel, which adds co-captured flanking sites alongside the 1240k probes and increases local LD (Mallick et al., 2024). To address both issues, we present ldprio, which resolves each high-LD pair based on which nominated low-coverage samples are called at each SNP, their overall coverage, and how many sites each has already retained, alongside an empirical LD-scanning mode that recommends physical pruning windows and flags long-range LD regions for exclusion.

## 2 Methods

### Input and QC

ldprio reads PLINK binary filesets (bed, bim, fam) and prunes autosomes (1–22 by default, or --autosome-num for non-human samples). Users supply two sample lists: an LD reference (--ld-samples; samples to estimate LD) and priority samples (--priority-samples; the low-coverage genomes to prioritise). LD independence holds only with respect to the LD reference samples supplied; the LD reference should therefore come from populations related to the samples being analysed. Optional QC is computed on the LD reference samples only: site missingness (--geno), minor allele frequency (--maf), and a one-sided exact excess-heterozygosity filter (--excess-het; Wigginton et al., 2005) to remove problematic variants in repetitive regions.

### LD graph

For each pair of SNPs within a window—defined by variant count (default 200) or physical distance (--window-kb)—ldprio computes the exact Pearson *r*^2^ between genotypes across LD-reference samples called at both sites, connecting pairs at or above the threshold as edges in an LD graph.

### Selection

The output is a maximal independent set of this graph, built greedily: SNPs covered by at least one priority sample (the priority pool) first, followed by the remaining SNPs in physical position order. In the default adaptive weighting, a pool SNP u is scored from the priority samples S(u) that have calls at it:

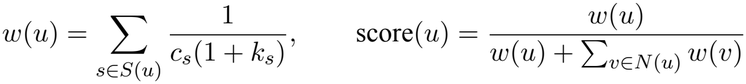

Here *c*_*s*_ is the number of QC-passing autosomal SNPs sample s has calls at, *k*_*s*_ is how many of them are already kept, and N(u) is u’s still-available pool neighbours. This gives sparser samples greater weight (via 1/*c*_*s*_) and diminishing returns as a sample accumulates kept sites (via 1/(1 + *k*_*s*_)). Dividing by the combined weight of u and its still-available pool neighbours follows the GWMIN2 greedy heuristic for weighted independent sets (Sakai et al., 2003), implemented with a priority queue using lazy score updates and periodic full refreshes. At each step, an approximately highest-scoring SNP is kept and its neighbours are dropped. This score favours SNPs with high weights relative to the combined weights of their priority-pool neighbours. This penalises SNPs linked to many competing variants, unlike PLINK’s MAF-based choice, which favours common variants that often sit in denser LD blocks. Ties in score are broken by fewer still-available priority-pool neighbours, then by physical position. An optional --transv flag first breaks ties in favour of transversions, which are unaffected by ancient DNA deamination.

### Cleanup and recovery

For variant-count windows, removing pruned variants causes each window of consecutive retained SNPs to span a wider genomic distance, which can bring previously separated linked SNPs into the same window. ldprio therefore iteratively re-evaluates LD among retained SNPs—re-applying greedy selection to the retained-SNP LD graph in each pass—until convergence or a user-defined maximum number of cleanup passes (default 10; warning if not converged) is reached. Following convergence, a recovery step attempts to restore excluded SNPs, sites excluded only because of a linked SNP that was later removed during cleanup, without introducing additional pairs above the *r*^2^ threshold, processing priority-pool SNPs first.

### LD diagnostics and region exclusion

The widely used PLINK setting (--indep-pairwise 200 25 0.4) was adopted from earlier ∼500–600k SNP-array studies (e.g. Behar et al., 2010; Lazaridis et al., 2014), where 200 SNPs span ∼1 Mb. However, this setting does not necessarily hold across every genotyping array, marker density, or population. Fixed variant-count windows shrink on denser panels (e.g. post-QC, 200 SNPs span a median of 1.02–1.19 Mb on Human Origins vs 353–429 kb on 2M), and megabase-scale LD blocks can persist in fine-scale PCA even after pruning (Price et al., 2008). To address this, ldprio provides a diagnostic mode (--ld-scan) whose flagged regions can be excluded pre-QC via --exclude-bed (which also accepts user-supplied BED files). Using 10^6^ random inter-chromosomal SNP pairs, --ld-scan first estimates background LD inflation (*λ* = mean(*nr*^2^), where n is the pairwise LD-reference sample count) and false-LD rate, warning if the reference is strongly structured (*λ* > 1.5). It then recommends a physical window beyond which cumulative excess linked pairs fall to *≤*0.01 per SNP above the far-distance (3–5 Mb) cis baseline. Finally, it scans >1 Mb pairs to flag regions strongly enriched for long-range LD ( *≥* 5 *×* above a distance-matched cis-null, Bonferroni Poisson p < 0.05) into a reviewable BED file.

### Comparison

We compared ldprio with PLINK2 (Chang et al., 2015, v2.0.0-b.1.4; hereafter PLINK), with the same LD reference, QC (--maf 0.01 --geno 0.05 on the LD reference) and threshold (PLINK: --indep-pairwise 200 25 0.4; ldprio: 200-variant window, *r*^2^ 0.4), in two modes: standard pruning, and pruning with the additional flag --indep-preferred, listing every SNP called in at least one nominated sample. As including all nominated samples can saturate --indep-preferred, in mixed-coverage benchmarks we also tested stricter preferred lists restricted to the sparsest subset of nominated samples (coverage tiers). Retention is the share of a sample’s called autosomal sites in the input panel that survived QC and pruning. LD independence was checked by repruning each output with PLINK using --keep on the same LD reference and QC settings. We also quantified residual LD within 1 Mb across all pruned panels (plink2 --r2-unphased --ld-window-kb 1000 --ld-window-r2 0.4), splitting pairs by distance (*≤* 300 kb vs 300 kb–1 Mb) and MHC overlap (chr6:25–35 Mb), alongside a 1 Mb physical-window PLINK control (--indep-pairwise 1000kb 1 0.4). As we find that ldprio can retain more overall pruned SNPs than PLINK at the same *r*^2^, we also compared ldprio against PLINK relaxed to *r*^2^ = 0.45 to match panel size and checked the minor allele frequency distribution of retained SNPs.

### Data

Retention benchmarks (i-iv) used the Southern Arc dataset (Lazaridis et al., 2022; 1,150,639 autosomal 1240k SNPs and its 593,124-SNP Human Origins subset across 5,940 individuals), using 73 Western Eurasian modern diploid genomes (designated .DG in AADR) as the LD reference in (i) and all 292 worldwide .DG genomes in (ii-iv). Downstream validation (v) used modern HGDP (Bergström et al., 2020) and 1000 Genomes Project (The 1000 Genomes Project Consortium, 2015) .DG genomes from AADR v54.1 (Human Origins panel for global and regional ADMIXTURE) and AADR v66.2M (1,878,396 autosomal SNPs for smartpca, and restricted to Human Origins SNP IDs for ADMIXTURE).

i. Southern Arc low-coverage cohort: all 91 published ancient genomes (Lazaridis et al., 2022) with <5% 1240k coverage and *≥*5,000 called sites (5,004–56,693 sites; retained as published).
ii. Controlled coverage: 20 ancient West Asian and European individuals with >900,000 1240k sites (Supplementary Table S1) randomly downsampled to 5,000, 15,000, 30,000, 60,000, or 120,000 sites (three replicates; also evaluated on Human Origins), nominated either one tier at a time (20 genomes; uniform) or all five tiers together (100 genomes; mixed).
iii. Epipaleolithic Natufian samples (Lazaridis et al., 2016), a key Levantine population represented in the dataset by six published samples, mostly at very low coverage: five carry 12,883–29,423 called sites on 1240k and only one reaches 122,713 sites (6,879–65,350 on Human Origins).
iv. Priority-sample scaling: up to 1,334 additional low- to moderate-coverage ancient genomes (5,000–150,000 1240k sites) added alongside the six Natufians either in random order (same order for both methods, modelling typical mixed-coverage cohorts) or sparsest first (a conservative stress test adding the sparsest competitors first), with 200 held-out low-coverage genomes verifying non-nominated retention.
v. Downstream ADMIXTURE and PCA validation: evaluated across three cohorts of unrelated diploid (.DG) genomes — Global (172 reference samples, 32 test; mean Hudson *F*_ST_ = 0.144), Regional West/South-Central Eurasia (90 reference samples, 20 test; mean Hudson *F*_ST_ = 0.033), and Sub-regional East Asia (CHB, JPT, CDX; 120 reference samples, 24 test; mean *F*_ST_ = 0.011; full panel details in Supplementary Tables S7-S8). Across four rotated mixed-coverage replicates, test genomes were downsampled prior to QC to 5,000, 10,000, 20,000, or 40,000 called sites, pseudo-haploidised, and pruned under standard PLINK, PLINK --indep-preferred, and ldprio using reference samples for QC (--maf 0.01 --geno 0.05) and LD (200-variant window, *r*^2^ = 0.4).

In ADMIXTURE v1.3.0 (Alexander et al., 2009; K = 9, 4, 3), allele frequencies were learned unsupervised on each method’s reference samples and held fixed (-P) when projecting both downsampled and full-coverage diploid test genomes onto that method’s matrix, measuring self-referenced TVD (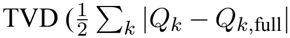; mean reference-ancestry shift between ldprio and PLINK panels 0.10–0.39%). For 2M PCA, we computed principal components on the reference samples in EIGENSOFT smartpca v18725 (Patterson et al., 2006) and projected both the full-coverage diploid truth and downsampled test genomes onto those axes in a single run (altnormstyle: NO, lsqproject: YES, newshrink: YES, numoutlieriter: 0), measuring Euclidean PC1–2 (and regional PC1-3) drift in reference SD units. We also inspected PC1-PC4 SNP loadings across unpruned, PLINK, PLINK --indep-preferred, and ldprio panels (both 2M and Human Origins) in the three reference cohorts and two fine-scale cohorts (199 NW European and 358 East Asian reference samples after holding out 16 downsampled genomes per cohort across 5,000–40,000 sites; Supplementary Figures S3–S5). Accuracy was primarily evaluated as each test genome’s mean error across all four coverage tiers (counting each genome once), alongside a secondary summary for sparse genomes (≤10,000 sites). Methods were compared using two-sided paired Wilcoxon tests (Holm-adjusted in Supplementary Tables S7–S8), with paired 95% CIs at 40,000 sites used to bound any potential accuracy trade-off in the best-covered nominated genomes. We bounded theoretical per-sample retention via a greedy clique cover of each sample’s LD graph and verified implementation correctness and thread determinism in the Rust test suite.

## 3 Results

### Southern Arc low-coverage cohort

Across the 91 published Southern Arc genomes with <5% SNP coverage (5,004–56,693 called 1240k sites), ldprio kept 36.9% of each genome’s called sites on average (mean 7,707 SNPs), against 19.7% (4,851 SNPs) for standard PLINK and 23.1% (5,695 SNPs) for PLINK preferring all their SNPs (1.88*×* and 1.60 *×*, respectively; Figure 1A; Supplementary Table S2). Between them, the 91 genomes are called at 74.9% of the QC-passing panel (677,207 of 903,620 SNPs). Every one of the 91 genomes kept more sites with ldprio than with either PLINK mode, and the sparsest genome (5,004 called sites) rose from 19.6% (standard PLINK) and 23.7% (PLINK preferred) to 67.9% (3.46 *×* over standard PLINK and 2.86*×* over PLINK preferred). Restricting PLINK’s preferred list to only the sparsest subsets of genomes (coverage tiers) improved mean retention to at most 29.2% (Supplementary Table S2), yet ldprio still retained 1.23–1.31 *×* more sites in total than the best tier lists.

**Figure 1:**
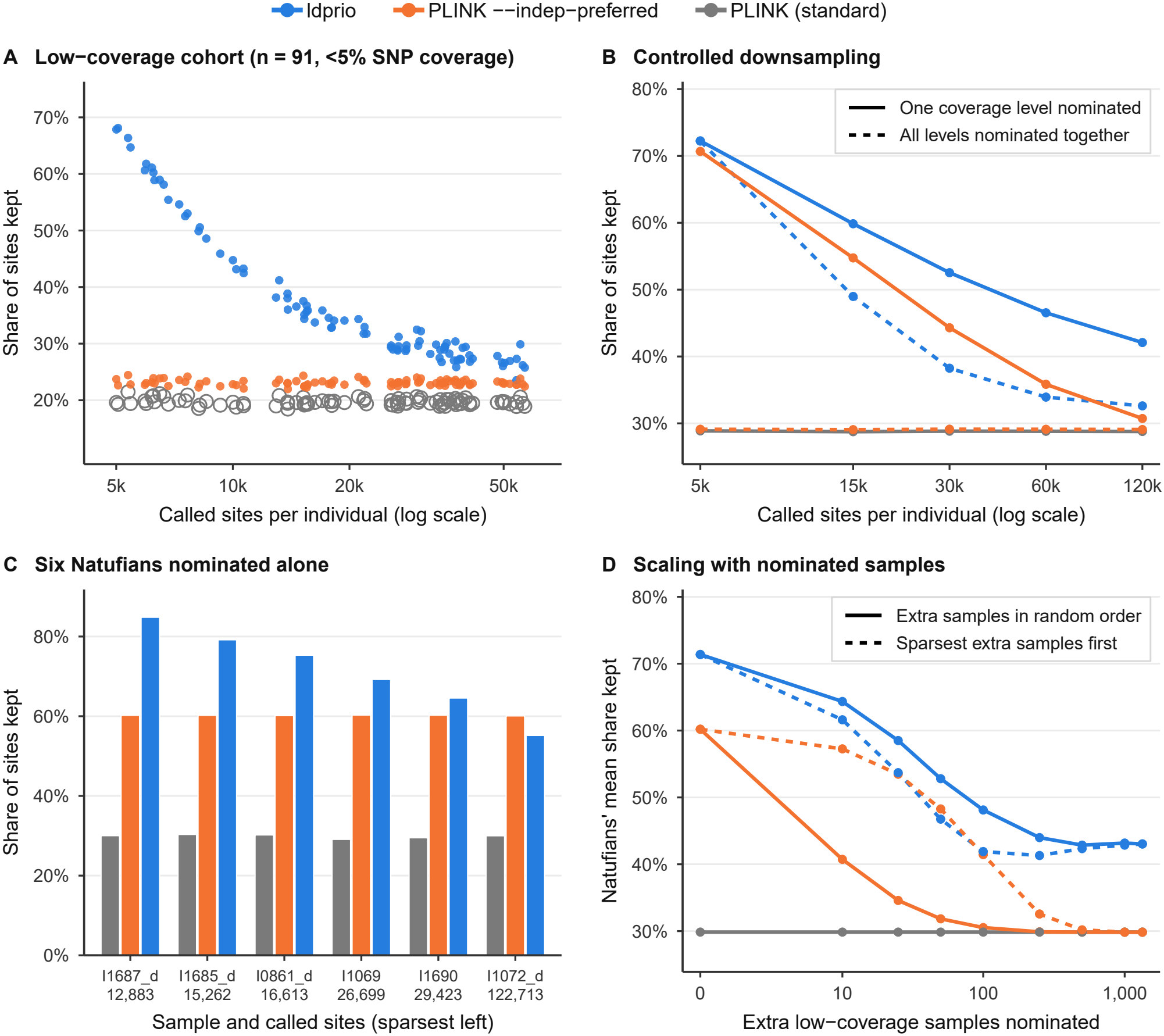
Share of each sample’s called sites kept by standard PLINK pruning, PLINK --indep-preferred and ldprio on the 1240k sites. (A) Southern Arc low-coverage samples (91 published genomes with <5% coverage, 5,004–56,693 called sites; 73 regional Western Eurasian LD reference; Supplementary Table S2). (B) Downsampled individuals: 20 per coverage level, nominated one level at a time (solid) or all five levels together (dashed); means over three replicates. (C) The six Natufians nominated alone, sparsest left (Supplementary Table S6). (D) The six Natufians’ mean share as further low-coverage samples are nominated, in random order (solid; one random order for both methods) or sparsest first (dashed). Southern Arc dataset; LD reference: 73 regional Western Eurasian .DG genomes (A) or 292 worldwide .DG genomes (B-D); --maf 0.01 --geno 0.05; 200-variant window, *r*^2^ 0.4; PLINK v2.0.0-b.1.4; ldprio v2.6.1, adaptive weighting.

As ldprio’s maximal independent set retains a ∼13% larger pruned panel than PLINK at *r*^2^ = 0.40 (246,350 vs 218,612–218,942 SNPs), we tested whether higher per-sample retention was simply a side effect of panel size: relaxing PLINK to *r*^2^ = 0.45 matched ldprio’s panel (245,933–247,333 vs 246,350 SNPs), yet the 91 genomes still kept at most 31.5% on average (and at most 55.0% for the sparsest genome) against 36.9% (67.9%) with ldprio (Supplementary Table S3). Median minor allele frequency was identical for ldprio and PLINK preferred (0.185).

### Controlled coverage

Across 20 high-coverage ancient genomes randomly downsampled to 5,000–120,000 1240k sites (three replicates; nominated one SNP coverage level at a time), standard PLINK kept 28.8–28.9% of every individual’s sites regardless of coverage (Figure 1B; Supplementary Table S4). PLINK preferred nearly matched ldprio for the sparsest individuals (70.7% vs 72.2% at 5,000 called sites), but fell faster as SNP coverage rose, because 20 individuals at higher coverage cover more of the panel and compete for the same blocks. ldprio’s advantage over it grew from 1.02 *×* at 5,000 sites to 1.37 *×* at 120,000 (2.50 *×* to 1.46 *×* over standard pruning). With all five levels nominated together, the preferred list covered almost the whole panel and PLINK preferred kept 29.1% at every level, similar to standard pruning, while ldprio still kept 72.2% of the sparsest individuals’ sites and more at every level than both standard PLINK and the all-samples preferred list (Figure 1B; Supplementary Table S5). Across all 100 mixed-coverage genomes, ldprio kept 1.22*×* more sites in total than PLINK preferred, and 1.14*×* more even when PLINK preferred was restricted to only the sparsest samples (*≤*15,000 sites; Supplementary Table S5). Human Origins sites showed the same pattern, with ldprio keeping 1.01–1.26*×* more sites than PLINK preferred per coverage level (Supplementary Table S4) and 1.15*×* more when all five levels were nominated together.

### Natufian benchmark

For the six Natufian samples nominated alone, PLINK preferred kept a mean of 60.2% of each sample’s called 1240k sites and ldprio kept 71.4% on average (55.2–84.8% across individuals), against 29.9% for standard pruning (Figure 1C; Supplementary Table S6). ldprio’s advantage over preferred pruning ranged from 1.41*×* for the sparsest Natufian to 0.92*×* for the best-covered (I1072_d, 122,713 sites), whose contested SNPs went to its sparser group-mates. On the Human Origins sites, the mean shares kept per sample were 72.3% for ldprio, 64.1% for PLINK preferred and 36.4% for standard pruning.

### Priority-sample scaling

Nominating additional low-coverage samples alongside the six Natufians separated the two methods further (Figure 1D). With ten random extra samples, the PLINK preferred list already covered half the panel (51.2%) and the Natufians’ share under PLINK preferred fell from 60.2% to 40.7%, while ldprio kept 64.4%; by 250 extra samples the preferred list had saturated (99.6% of the panel) and PLINK preferred fell back to standard pruning (29.9%), whereas ldprio still kept 44.0% (43.0% at 1,334 extra samples). When the sparsest samples were added first, ldprio passed contested blocks to them, so with 25–100 sparsest-first extras the Natufians kept about the same under both methods (0.97–1.01 *×*), while the added samples kept 1.29–1.32 *×* more. No sample, nominated or held out, kept fewer sites than with standard pruning in any run.

### Independence, optimality and window

Re-pruning with PLINK removed no SNP from any ldprio output. PLINK’s own outputs lost 0.4–0.5% on re-pruning, because removing intervening SNPs brings previously distant linked pairs into the same 200-variant window. Quantifying residual LD within 1 Mb across all 11 benchmark panels confirmed that, despite retaining 6.2–12.7% more overall pruned SNPs than PLINK (6.2–7.8% on Human Origins; 8.9–12.7% on 1240k/2M), ldprio’s multi-pass cleanup leaves fewer residual pairs with *r*^2^ > 0.4 than either PLINK mode in every panel where residual LD occurs (Supplementary Table S9). Across nine of the 11 panels, ldprio left only 0–7 residual pairs within 1 Mb (versus up to 785 for PLINK), and on the two structured 2M panels it reduced residual pairs 8–35-fold (none within 300 kb). Simply widening PLINK to a 1 Mb physical window likewise eliminated most residual LD within 1 Mb (0–6 pairs), but remained coverage-blind and kept 2.1–4.5 *×* fewer sites in 5,000-site genomes than ldprio (Supplementary Table S9). When testing the six Natufians with physical windows of 250–1,000 kb, both outputs were independent and ldprio’s advantage was unchanged (1.18 *×* over PLINK preferred). Because finding the exact largest LD-pruned set is NP-hard, we computed an upper bound for each Natufian sample by partitioning its SNPs into mutually linked clusters (a clique cover, from which at most one SNP per cluster can be kept). Run on one Natufian sample at a time, ldprio’s greedy search retained at least 99.81% of this upper bound (e.g. 11,010 of at most 11,012 SNPs for I1687_d); nominated jointly, the six reached 79–99% of their individual bounds, showing that the difference reflects competition between samples rather than heuristic loss.

### Downstream ADMIXTURE and PCA evaluation

Across the three levels of population differentiation—Global (mean *F*_ST_ = 0.144), Regional West/South-Central Eurasia (*F*_ST_ = 0.033), and Sub-regional East Asia (*F*_ST_ = 0.011)—retaining more LD-pruned sites with ldprio (2.24–2.77 *×* standard PLINK at 5,000 HO sites) translated directly into lower unsupervised ADMIXTURE projection error on the Human Origins callset (Figure 2A-C; full per-tier metrics, p-values, and 95% CIs in Supplementary Table S7). Specifically, ldprio’s accuracy gain grew as genetic differentiation decreased: all-tier mean ancestry error (total variation distance, TVD) fell by 18.4% in Global (K = 9), 25.4% in Regional (K = 4), and 32.2% in Sub-regional East Asia (K = 3) relative to standard PLINK (p *≤* 3.6 *×* 10^*−*5^), and by 12.8%, 8.6%, and 15.3% relative to PLINK preferred (p ≤ 0.0096 in Global and East Asia; p = 0.053 in Regional). Gains were largest in sparse genomes (*≤* 10,000 sites), increasing from *−* 22.9% in Global to *−* 43.0% in Sub-regional East Asia versus PLINK (−12.8% to − 22.8% vs preferred), consistent with recovered SNPs yielding the largest gains when resolving closely related populations. At 40,000 sites within these mixed-coverage downsamples (where ldprio prioritised sparser genomes), ldprio still showed numerically lower ancestry error than standard PLINK and was statistically indistinguishable from preferred PLINK across all three cohorts.

**Figure 2:**
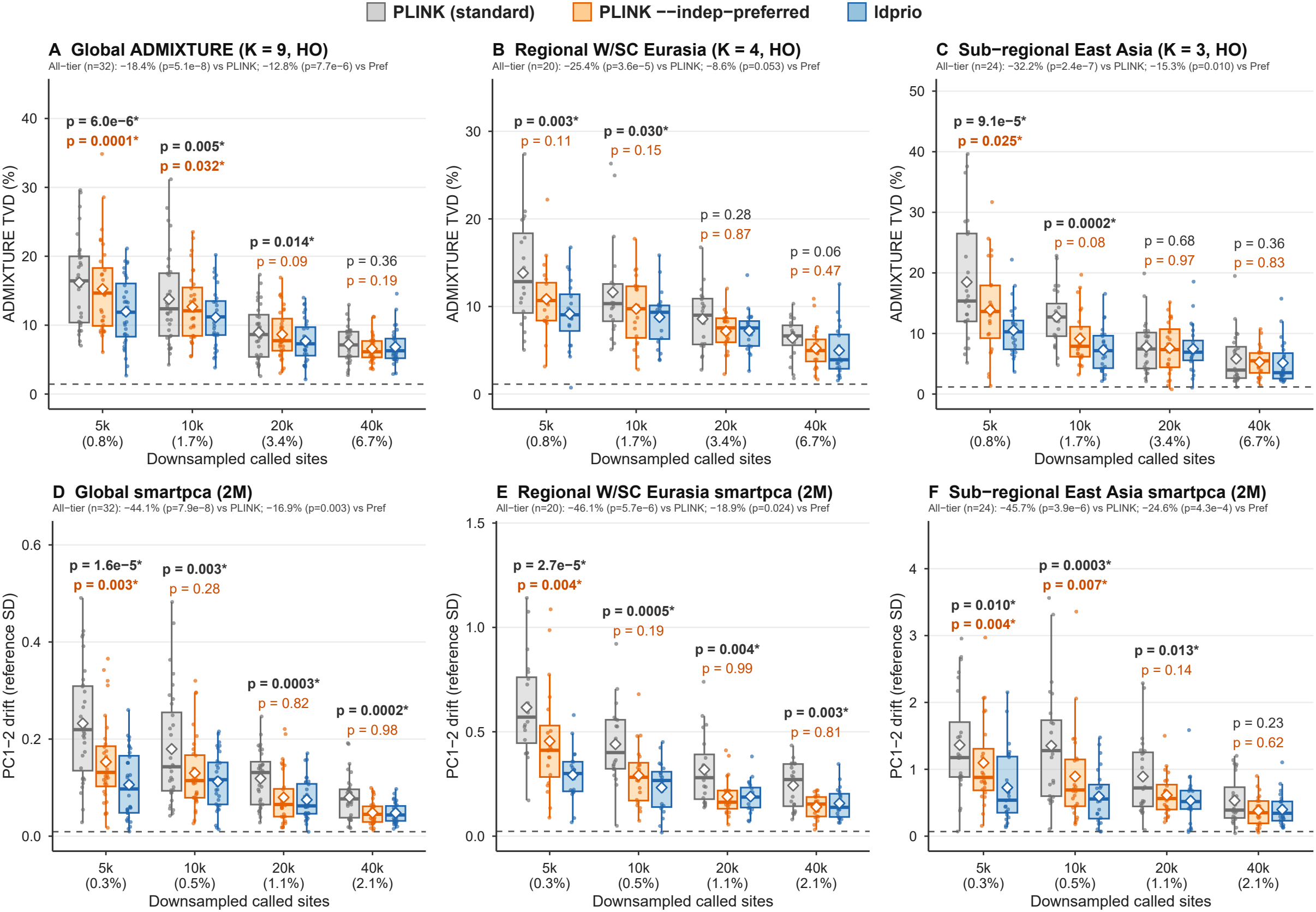
Downstream ADMIXTURE and smartpca accuracy across three levels of population differentiation on downsampled, pseudo-haploidised genomes (four rotated mixed-coverage replicates at 5,000, 10,000, 20,000, and 40,000 called sites). (A-C) Self-referenced unsupervised ADMIXTURE projection (Human Origins panel; TVD % relative to each method’s full-coverage diploid -P projection) for Global (K = 9; 172 reference samples, n = 32), Regional West/South-Central Eurasia (K = 4; 90 reference samples, n = 20), and Sub-regional East Asia (CHB, JPT, CDX; K = 3; 120 reference samples, n = 24; Supplementary Table S7). (D-F) Single-run joint smartpca v18725 projection drift (AADR 2M panel; Euclidean PC1–2 drift in reference SD units; truth and downsampled genomes projected onto the same reference axes; Supplementary Table S8). Boxes show median and IQR, white diamonds show means, and dashed lines mark unthinned pseudo-haploid baselines. Panel subtitles report primary all-tier per-genome cohort means; tier labels show unadjusted two-sided paired Wilcoxon p-values for ldprio versus standard PLINK (grey) and PLINK --indep-preferred (orange; bold with asterisk, p < 0.05; Holm-adjusted values in Supplementary Tables S7–S8).

In single-run joint smartpca projection on the 2M panel (3.29–4.62 *×* more sites than standard PLINK at 5,000 called sites; Figure 2D-F; Supplementary Table S8), projection error under standard PLINK increased nearly sevenfold in reference SD units from Global (0.153 SD) to Sub-regional East Asia (1.035 SD). Across all three cohorts, ldprio reduced all-tier PC1–2 drift by 44.1–46.1% relative to standard PLINK (p *≤* 5.7 *×*10^*−*6^) and by 16.9% (Global), 19.0% (Regional), and 24.6% (Sub-regional East Asia) relative to preferred PLINK (p *≤* 0.024). In sparse genomes (≤10,000 sites), drift fell by 46.9–51.4% versus PLINK and 22.8–33.6% versus preferred PLINK (p *≤* 0.0032), visibly tightening projected clusters (Figure 3A-C; Supplementary Figures S1–S2). At 40,000 sites, ldprio still showed numerically lower projection error than standard PLINK and no significant difference from preferred PLINK (Supplementary Table S8).

**Figure 3:**
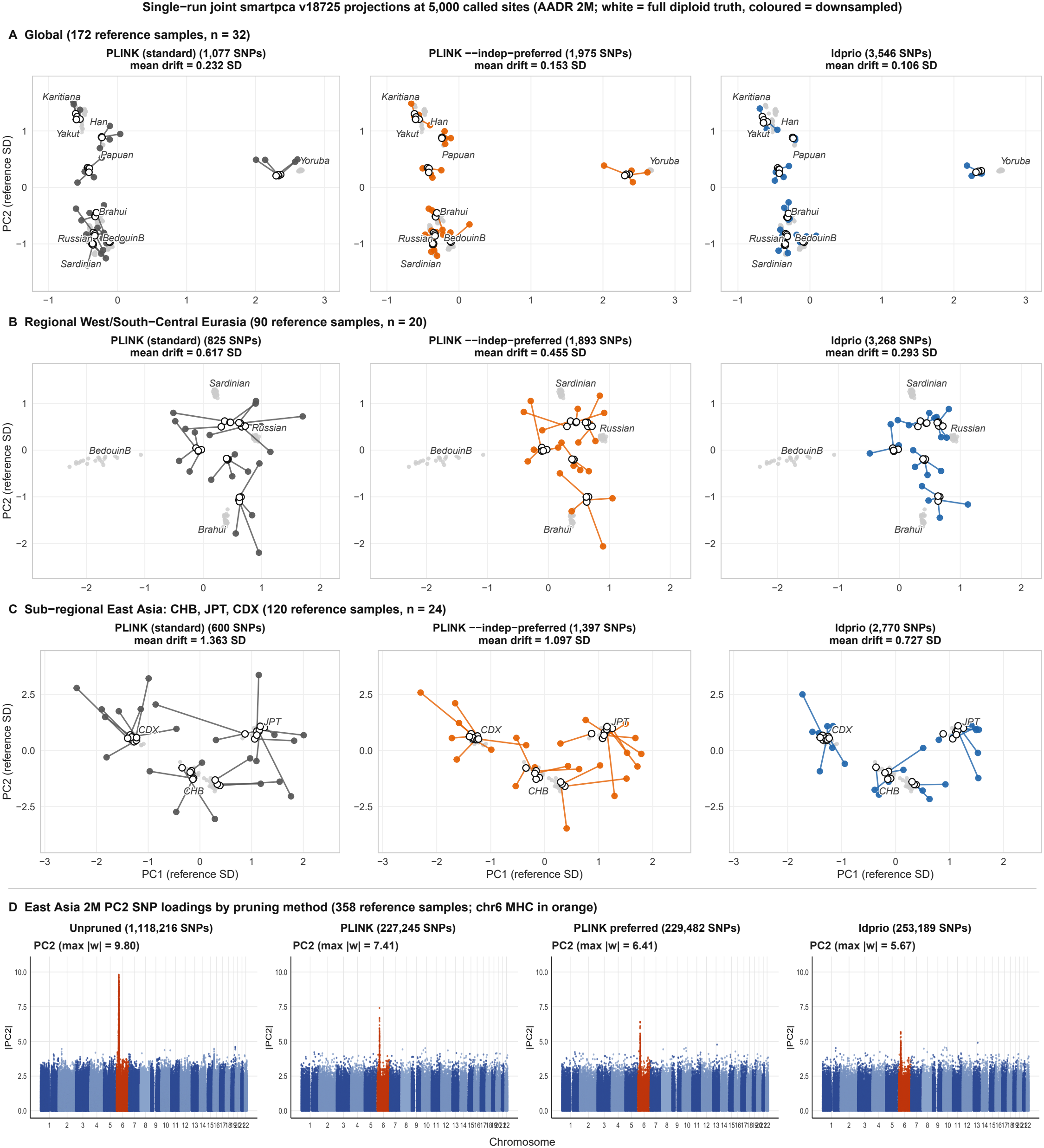
Single-run joint smartpca projections and genome-wide PC2 SNP loadings on AADR 2M sites. (A-C) Single-run joint smartpca v18725 projections at 5,000 called sites across Global (172 reference samples, n = 32), Regional West/South-Central Eurasia (90 reference samples, n = 20), and Sub-regional East Asia (CHB, JPT, CDX; 120 reference samples, n = 24; grey dots: reference samples; white circles: full diploid truth; coloured points and segments: downsampled projections; 10k and 20k scatters in Supplementary Figures S1–S2). (D) PC2 SNP-loading Manhattan plots (100% of SNPs plotted, altnormstyle: NO, numoutlieriter: 0) in 358 unrelated East Asian reference samples (CHB, CHS, CDX, KHV) across Unpruned, PLINK, PLINK --indep-preferred, and ldprio panels (chr6 MHC highlighted in orange). Despite retaining more pruned SNPs (253,189 vs 227,245 for PLINK), on 2M, ldprio attenuates the chr6 MHC spike (max |*w*| = 5.67 vs 7.41 for PLINK; 26.7% vs 40.2% of top 0.1% loadings; 0 vs 472 residual MHC pairs within 1 Mb; full 2M and Human Origins PC1-PC4 grids in Supplementary Figures S3–S5).

On the 2M AADR panel, SNP-loading checks across unpruned and all three pruned callsets confirmed that unpruned PCA is heavily distorted by long-range LD blocks (Price et al., 2008): chr6 MHC and chr8p23.1 accounted for 71.9–100% of top 0.1% loadings on PC2-PC4 in NW Europeans, and chr6 MHC accounted for 99.6–100% in East Asians. Pruning with ldprio removed these loading peaks in NW Europeans (0.0–1.4%, matching PLINK) and attenuated the residual East Asian PC2 MHC signal more strongly than PLINK (26.7% vs 40.2% of top 0.1% loadings; Figure 3D; Supplementary Figure S4). On Human Origins, all three methods roughly halved the East Asian PC2 MHC signal (22.5–24.6% vs 49.9% unpruned; Supplementary Figure S5). Nonetheless, a substantial East Asian PC2 MHC signal still persisted after 200-SNP pruning on both panels (22.5–40.2% of top loadings), underscoring both that LD pruning can be necessary for fine-scale PCA and that fixed variant-count pruning alone does not always remove megabase-scale LD blocks.

### LD diagnostics and long-range region exclusion

On the fine-scale references (374 East Asians and 215 NW Europeans; background LD inflation *λ* = 1.01–1.02), ldprio --ld-scan recommended a 750 kb physical window in East Asians on both Human Origins and 2M, and 700 kb in NW Europeans on both panels. This is consistent with physical LD decay being governed mainly by population recombination rates and demographic history rather than marker density. By contrast, a fixed 200-SNP window spanned at least 700–750 kb at >91% of Human Origins sites, but at <10% of 2M sites.

On 2M, --ld-scan flagged 21 long-range (>1 Mb) LD regions in East Asians (1.23% of post-QC SNPs) and 23 in NW Europeans (1.40%), recovering the chr6 MHC, the European chr8p23.1 and chr17q21.31 inversions, and pericentromeric blocks. Pruning the 374 East Asian 2M samples with the scan’s BED (--exclude-bed) and the suggested --window-kb 750 (271,965 SNPs) left only 39 residual pairs within 1 Mb (all >750 kb) and removed the residual PC2 MHC loading peak compared with 200-SNP ldprio pruning on the same samples (273,373 SNPs), cutting top-0.1% MHC loadings from 30.0% to 2.6% (PC4: 5.9% to 0.4%).

### Runtime and memory

On the full benchmark dataset (1,150,639 SNPs *×* 5,940 individuals; 292 LD-reference samples) nominating the six Natufians, ldprio took a median of 18.1 s on one thread (449 MB peak memory) and 7.2 s on eight threads (453 MB) on an Apple M2 Pro (five runs each). Nominating all 1,340 low-coverage samples (the six Natufians plus all 1,334 additional low-coverage genomes) on the same dataset took a median of 25.5 s on one thread (935 MB peak memory) and 14.3 s on eight threads (940 MB). Running --ld-scan on the Human Origins and 2M reference panels (n = 90–374 reference samples; 400k-1.35M post-QC SNPs) took ∼1–4 s on eight threads (∼360–500 MB peak memory).

## 4 Discussion

Prioritising SNPs carried by low-coverage samples recovers variants that standard PLINK LD pruning discards, and PLINK’s --indep-preferred option works well when only a few samples of similar low coverage are nominated. In practice, however, ancient DNA studies routinely combine many samples with variable coverage, where a preferred list can saturate the panel and fall back to standard pruning. By weighting linked SNPs adaptively by sample coverage and retained count, ldprio mitigates this saturation and retains in our analyses a 1.60–1.88 *×* higher share of called sites (1.35–1.59 *×* more LD-pruned SNPs on average; up to 3.46 *×* for the sparsest genome). These improvements were achieved without observed reductions in retention among the non-nominated samples evaluated here, while maintaining a similar median minor allele frequency to PLINK. Because adaptive weighting prioritises the sparsest genomes, the best-covered nominated sample can occasionally retain slightly fewer sites than under PLINK preferred when nominated alongside much sparser genomes (e.g. 0.92 × for I1072_d); in practice, users should nominate specifically the low-coverage genomes, rather than higher-coverage samples that already retain sufficient independent sites, and choose an LD reference panel matched to the ancestry of the study cohort.

Our downstream ADMIXTURE and PCA benchmarks across global, regional, and sub-regional cohorts demonstrate that preserving LD-pruned sites translates into lower ancestry and projection error, cutting all-tier cohort error by 18–32% (ADMIXTURE) and 44–46% (smartpca) relative to standard PLINK, and by 9–15% and 17–25% relative to PLINK preferred (23–43% and 47–51% vs PLINK in sparse *≤* 10,000-site genomes). Notably, our mixed-coverage benchmark is conservative: larger ancient DNA studies both saturate PLINK --indep-preferred much faster (Figure 1D) and typically choose higher values of K in ADMIXTURE, where resolving more ancestry components requires more independent SNPs and widens ldprio’s practical advantage further. Moreover, rather than trading independence for panel size, ldprio retains more independent SNPs genome-wide (∼6–13% more than PLINK) while leaving less residual LD and yielding cleaner fine-scale PCA loadings (Supplementary Figures S3–S5).

In ancient DNA studies, model-based clustering with ADMIXTURE routinely uses an LD-pruned dataset, whereas practices for PCA vary, with some studies pruning and others running PCA on unpruned panels. Although top PCs in strongly differentiated cohorts reflect genome-wide divergence even without pruning (Supplementary Figure S3A), resolving closely related populations requires both more independent markers (Patterson et al., 2006) and effective LD pruning to prevent megabase-scale LD blocks from dominating top PCs (Price et al., 2008; Supplementary Figures S3–S5). Coverage-aware pruning will therefore become increasingly valuable as ancient DNA datasets grow in sample size and shift toward denser capture and whole-genome shotgun panels. In addition, as LD decay and long-range blocks depend on both the reference population and panel design, --ld-scan offers a fast alternative to fixed variant-count heuristics and curated exclusion lists. As these outputs are derived empirically without assuming human coordinates, the workflow is also applicable to non-human ancient DNA studies where LD decay varies widely.

Although ldprio considers only whether a site is called rather than which allele is carried, pre-existing non-random missingness from ancient DNA damage or reference-mapping bias could still influence which variants are retained. Overall, ldprio provides a fast, zero-dependency, coverage-aware alternative to standard LD pruning that preserves more informative data in low-coverage genomes and improves the stability of downstream ancestry inference.

## 5 Software availability and implementation

ldprio is written in Rust, parallelised with Rayon, and released under the MIT license at https://github.com/malmarri/ldprio (version 2.6.1; archived at https://doi.org/10.5281/zenodo.25407097), with precompiled binaries for Linux (x86_64, ARM64) and macOS (Apple Silicon, Intel) that need no dependencies. Outputs are a SNP list, a pruned PLINK fileset, an optional self-contained HTML report, and (under --ld-scan) an LD-decay table and exclusion BED file.

## Author contributions

M.A.A. conceived the method, developed the software, performed benchmarks and drafted the manuscript. M.H. advised on the study design and revised the manuscript.

## Acknowledgements

AI-assisted coding (Gemini 4 Neon) was used to support software development and manuscript editing. All edits were independently reviewed by the authors.

## Data availability

All genotype datasets analysed are publicly available: the Southern Arc dataset (Lazaridis et al., 2022) at https://doi.org/10.7910/DVN/3AR0CD and the Allen Ancient DNA Resource (AADR v54.1 Human Origins and v66.2M 2M panels, with East Asian Human Origins ADMIXTURE genotypes extracted from v66.2M at Human Origins sites; Mallick et al., 2024; incorporating the HGDP modern diploid genomes of Bergström et al., 2020 and 1000 Genomes Project genomes of The 1000 Genomes Project Consortium, 2015) at https://doi.org/10.7910/DVN/FFIDCW. Benchmark scripts, sample lists, archived summary tables, and plotting code for the analyses and figures presented in this paper are available at https://github.com/malmarri/ldprio/tree/master/paper_benchmarks.

