## Supplementary Figures and Tables for "ldprio: coverage-aware LD pruning for low-coverage genomes"

---

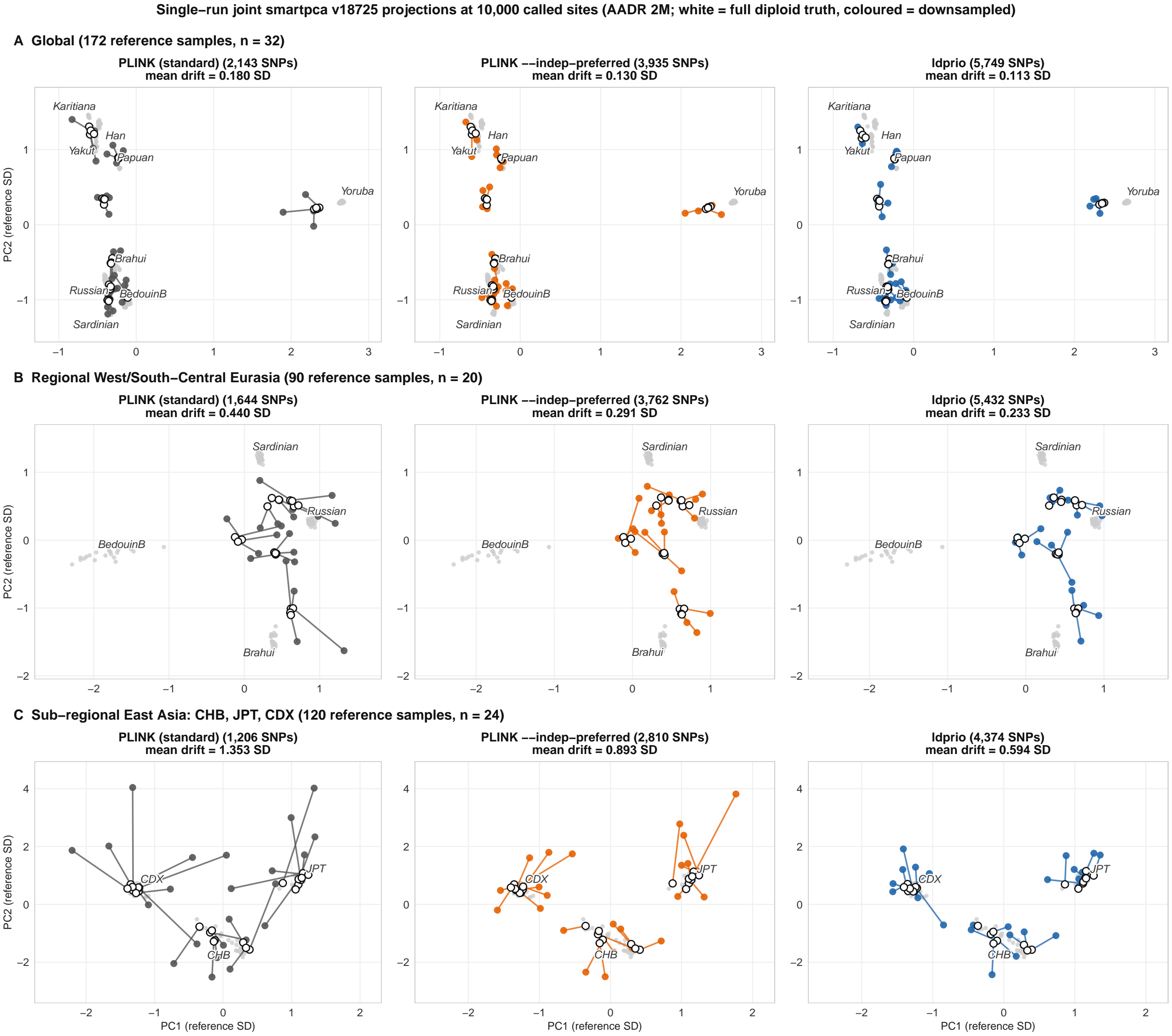

**Figure S1:** Visual single-run joint smartpca v18725 projections at 10,000 called sites (AADR 2M) across all three levels of population differentiation (Global, Regional West South-Central Eurasia, Sub-regional East Asia; PLINK standard | PLINK --indep-preferred | ldprio).

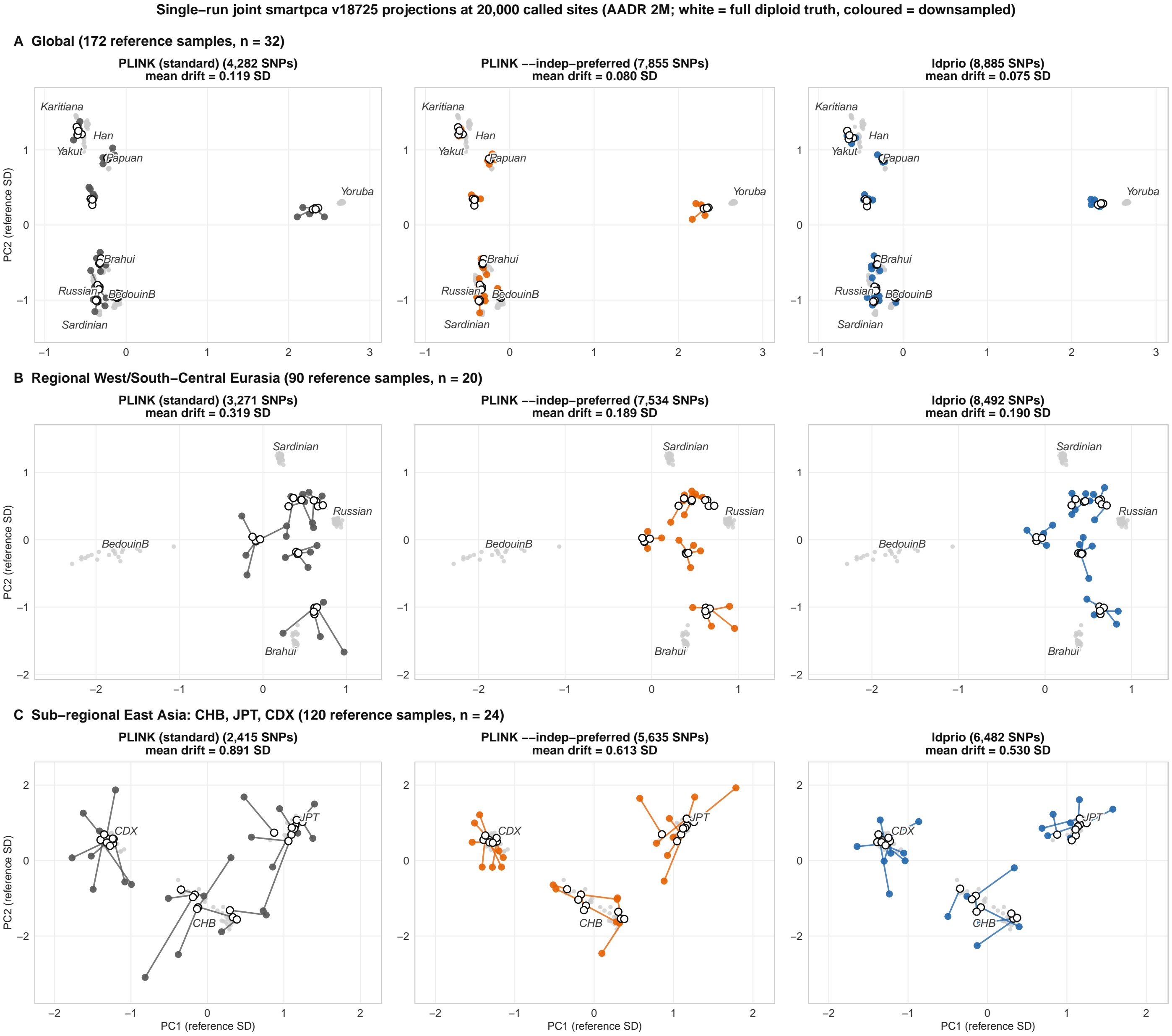

**Figure S2:** Visual single-run joint smartpca v18725 projections at 20,000 called sites (AADR 2M) across all three levels of population differentiation, demonstrating convergence between ldprio and PLINK --indep-preferred at higher coverage while outperforming standard PLINK.

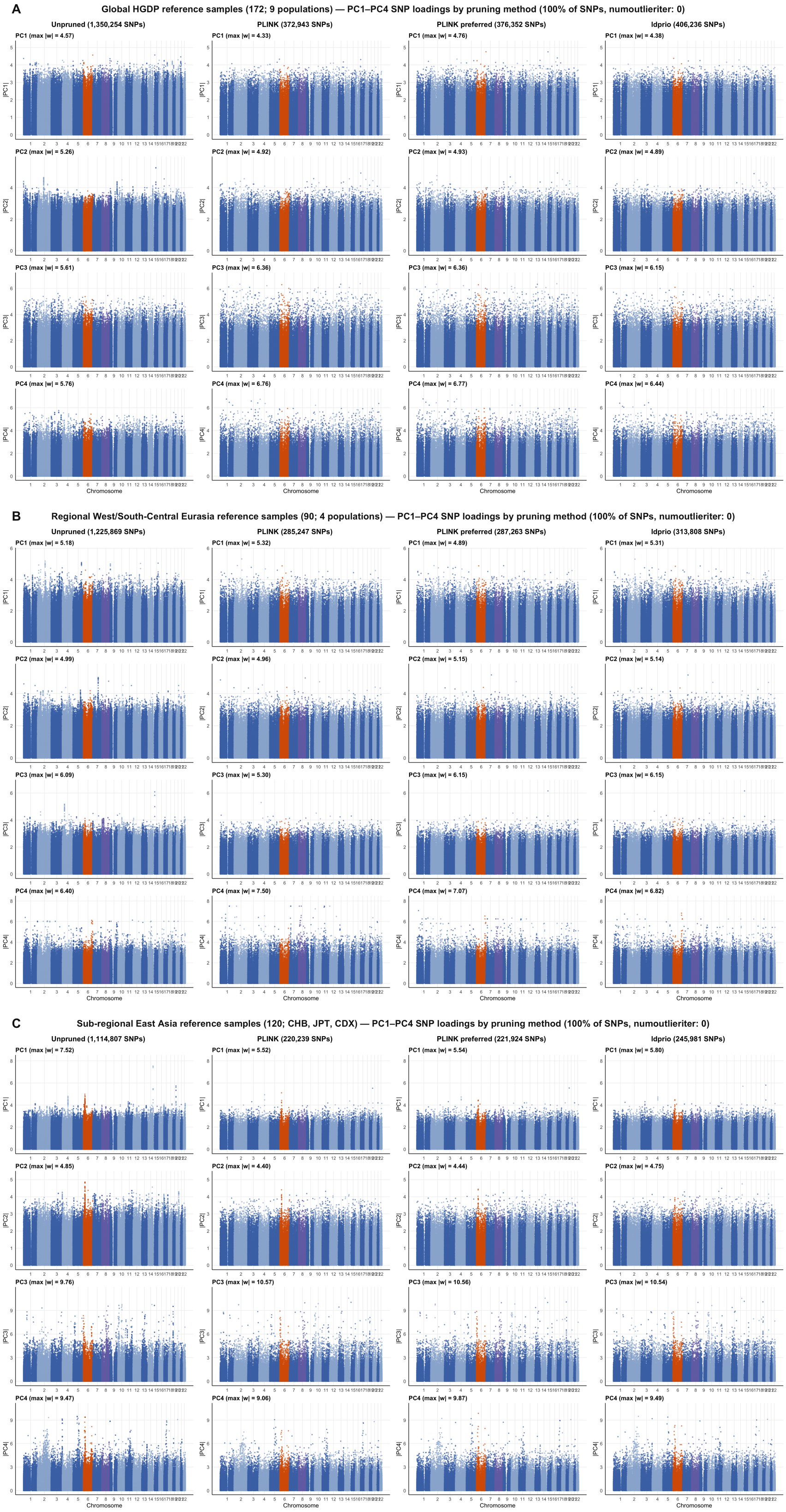

**Figure S3:** PC1–PC4 SNP-loading Manhattan plots (100% of SNPs plotted, altnormstyle: NO, numoutlieriter: 0) on AADR 2M across all four panels (Unpruned, PLINK, PLINK --indep-preferred, ldprio) for the three downstream benchmark reference cohorts: (A) Global (172 reference samples), (B) Regional West/South-Central Eurasia (90 reference samples), and (C) Sub-regional East Asia (CHB, JPT, CDX; 120 reference samples). On Sub-regional East Asia PC2, ldprio reduces top-0.1% MHC loading share to 4.1% versus 9.1% (PLINK) and 9.5% (PLINK preferred; unpruned 31.5%). Human Origins four-method counterparts are archived in the GitHub repository (paper_benchmarks/summary_data/loadings_by_arm_ho_all.tsv).

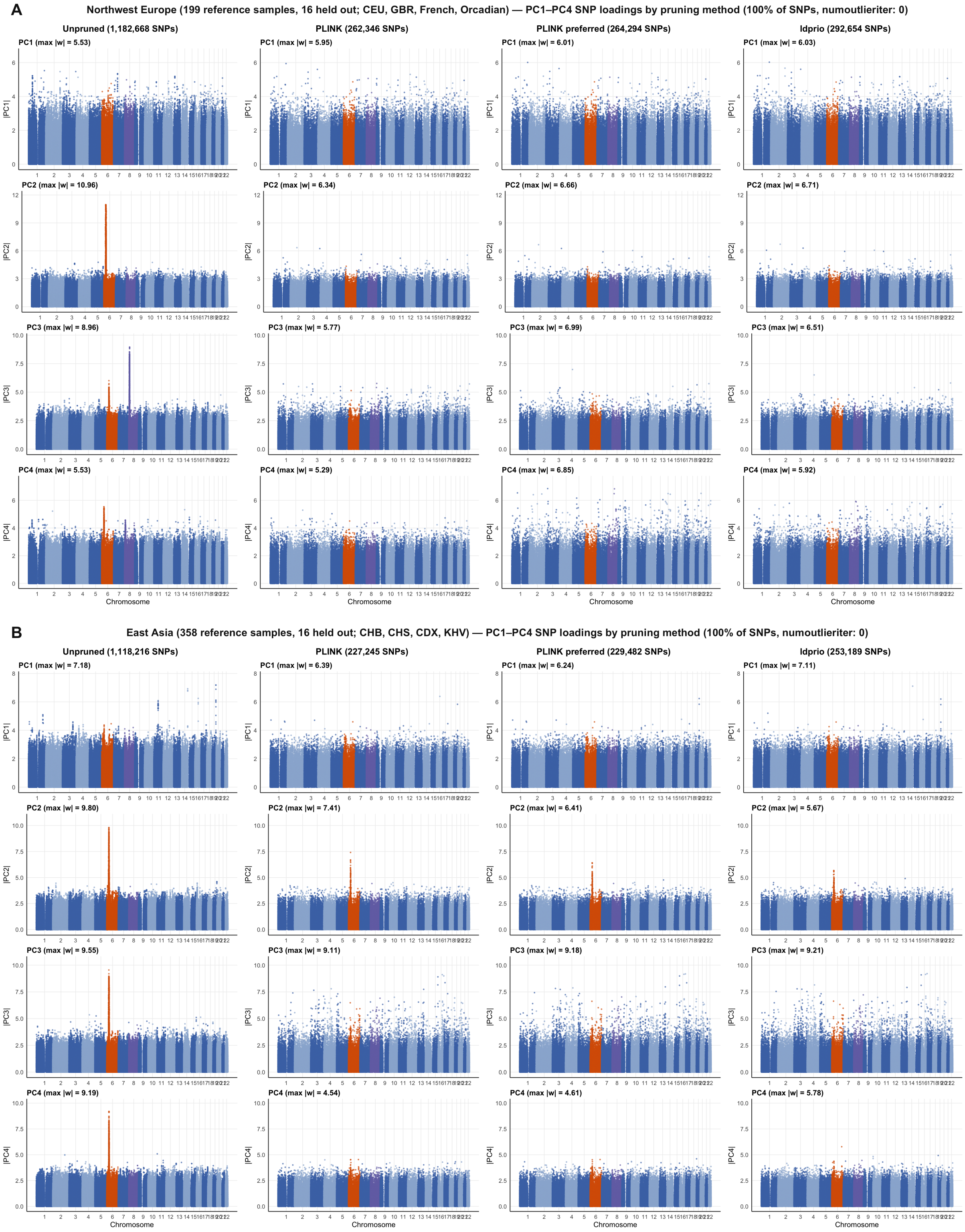

**Figure S4:** PC1–PC4 SNP-loading Manhattan plots (100% of SNPs plotted, altnormstyle: NO, numoutlieriter: 0) on AADR 2M across all four panels (Unpruned, PLINK, PLINK --indep-preferred, ldprio) in two fine-scale cohorts after holding out 16 downsampled genomes per cohort across 5,000–40,000 sites. (A) 199 unrelated Northwest European .DG reference samples (CEU, GBR, French, Orcadian; --king-cutoff 0.0442, excluding extreme PC2 outlier HGDP00521.DG): unpruned PC2–PC4 are 71.9–100% dominated by chr6 MHC and chr8p23.1; ldprio (292,654 SNPs) removes these loading peaks (0.0–1.4%, matching PLINK). (B) 358 unrelated East Asian .DG reference samples (CHB, CHS, CDX, KHV; --king-cutoff 0.0442): unpruned PC2–PC4 are 99.6–100% chr6 MHC; ldprio (253,189 SNPs) attenuates the residual PC2 MHC spike more strongly than PLINK (26.7% vs 40.2% of top 0.1% loadings, max $|w|$ = 5.67 vs 7.41; PC4: 5.9% vs 12.3%). Human Origins four-method counterparts are archived in the GitHub repository (paper_benchmarks/summary_data/loadings_by_arm_ho_all.tsv).

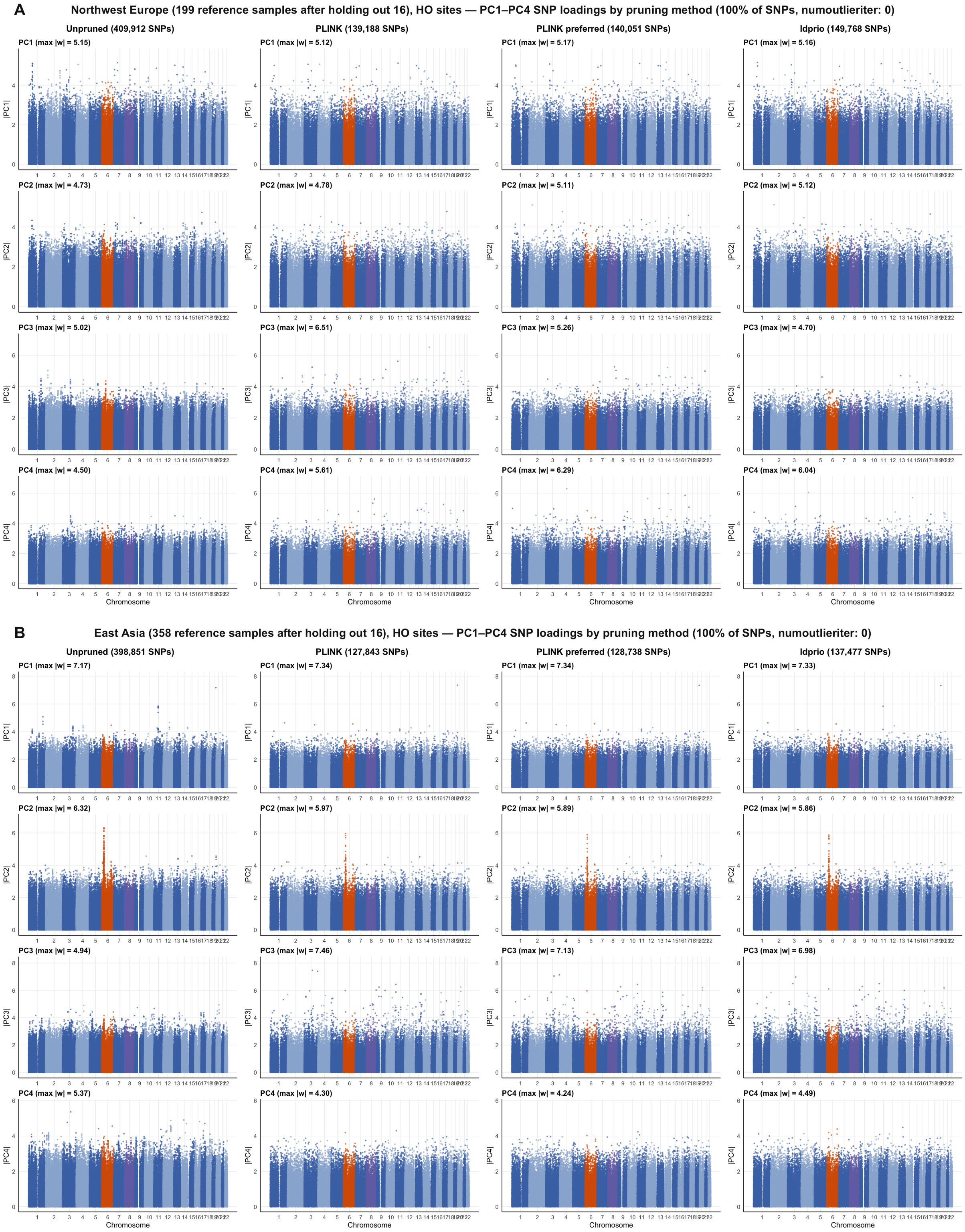

**Figure S5:** Human Origins (~593k) PC1–PC4 SNP-loading Manhattan plots (100% of SNPs plotted, altnormstyle: NO, numoutlieriter: 0) across all four panels (Unpruned, PLINK, PLINK --indep-preferred, ldprio) in the same two fine-scale cohorts as Supplementary Figure S4. (A) 199 unrelated Northwest European .DG reference samples (CEU, GBR, French, Orcadian): clean across all PCs even before pruning (0.0–1.5% top 0.1% loadings in MHC/8p23.1). (B) 358 unrelated East Asian .DG reference samples (CHB, CHS, CDX, KHV): unpruned PC2 shows moderate chr6 MHC enrichment (49.9% of top 0.1% loadings, max $|w| = 6.32$), which all three pruning methods cut roughly in half (22.5–24.6%; max $|w| = 5.86$ for ldprio vs 5.97 for PLINK; 0 residual MHC pairs within 1 Mb under ldprio vs 3 for PLINK and 1 for PLINK preferred). Human Origins counterparts for the three benchmark reference cohorts (Global, Regional, East Asia 120) are archived in the GitHub repository (paper_benchmarks/summary_data/loadings_by_arm_ho_all.tsv).

**Table S1:** The 20 ancient individuals with >900,000 called sites on the 1240k panel downsampled in the coverage benchmark. They were drawn from the Southern Arc dataset with >900,000 called autosomal sites and were neither .DG genomes nor Natufians: 10 from West Asia and 10 from Europe, one per group label and spread across countries, with a fixed random seed.

| Genome | Group | Region | Called sites (1240k) | Called sites (HO) | Publication |
| --- | --- | --- | ---: | ---: | --- |
| I0707 | TUR_Marmara_Barcın_N | West Asia | 989,345 | 553,434 | Mathieson et al., 2015 |
| I3913_all | IRN_DinkhaTepe_BIA_A | West Asia | 975,252 | 524,751 | Lazaridis et al., 2022 |
| SI-53.SG | LBN_Mdv | West Asia | 1,119,284 | 583,006 | Haber et al., 2019 |
| I1630 | ARM_Agarak_Mdv | West Asia | 950,124 | 515,224 | Lazaridis et al., 2022 |
| I3987 | JOR_LBA | West Asia | 912,297 | 488,991 | Agranat-Tamir et al., 2020 |
| I1169 | ISR_ChL | West Asia | 1,001,797 | 541,504 | Harney et al., 2018 |
| KK1.SG | GEO_Kotias | West Asia | 1,149,097 | 592,822 | Jones et al., 2015 |
| Bar8.SG | TUR_Marmara_Barcın_Hofmanova_N | West Asia | 1,140,766 | 588,800 | Hofmanová et al., 2016 |
| I4269_all | IRN_Hasanlu_IA | West Asia | 977,574 | 527,118 | Lazaridis et al., 2022 |
| SFI-34.SG | LBN_IA | West Asia | 953,937 | 505,810 | Haber et al., 2020 |
| SEC002 | ITA_Sardinia_LateC | Europe | 903,766 | 490,815 | Marcus et al., 2020 |
| I2450 | GBR_England_Bell_Beaker | Europe | 903,606 | 491,178 | Olalde et al., 2018 |
| bally.SG | IRL_MN | Europe | 1,149,739 | 592,999 | Cassidy et al., 2016 |
| DAV-A-8_38.SG | ISL_Pre_Christian | Europe | 979,762 | 518,881 | Ebenesersdóttir et al., 2018 |
| GB.SG | ROU_GuraBaciului_ChL | Europe | 1,116,437 | 578,603 | González-Fortes et al., 2017 |
| Chan.SG | ESP_HG | Europe | 1,035,761 | 562,194 | González-Fortes et al., 2017 |
| N28.SG | POL_BKG | Europe | 966,262 | 501,363 | Fernandes et al., 2018 |
| LugarCanto42.SG | PRT_MN | Europe | 1,088,912 | 563,695 | Martiniano et al., 2017 |
| scy009.SG | UKR_Scythian | Europe | 1,017,322 | 527,800 | Krzewińska et al., 2018b |
| vik_84001.SG | SWE_Viking.SG | Europe | 1,114,641 | 576,443 | Krzewińska et al., 2018a |

**Table S2:** Southern Arc low-coverage cohort: 91 published Southern Arc ancient genomes (Lazaridis et al., 2022) with <5% autosomal 1240k coverage and $\geq$5,000 called sites (5,004–56,693), grouped into five coverage bins (LD reference: 73 regional Western Eurasian modern .DG genomes; --maf 0.01 --geno 0.05; 200-variant window, $r^2$ = 0.4; shown in Figure 1A). Values are mean shares of called sites kept per genome under standard PLINK, PLINK --indep-preferred nominating all 91 genomes, the best coverage-tier PLINK preferred list (sparsest 25%, n = 23), and ldprio.

| Coverage bin | n | Called sites (1240k) | PLINK | PLINK preferred | Best tier | ldprio |
| --- | ---: | ---: | ---: | ---: | ---: | ---: |
| 5,000–10,000 | 19 | 5,004–9,279 | 19.9% | 23.2% | 51.5% | 57.8% |
| 10,000–20,000 | 23 | 10,006–19,411 | 19.5% | 22.9% | 26.7% | 37.2% |
| 20,000–30,000 | 15 | 21,100–29,847 | 19.8% | 23.2% | 21.7% | 30.5% |
| 30,000–45,000 | 24 | 30,085–41,594 | 19.7% | 23.1% | 21.7% | 28.5% |
| 45,000–57,532 (<5% cutoff) | 10 | 48,173–56,693 | 19.5% | 23.0% | 21.3% | 26.7% |
| **All (<5%)** | **91** | **5,004–56,693** | **19.7%** | **23.1%** | **29.2%** | **36.9%** |

**Table S3:** Panel-size-matched control on the Southern Arc low-coverage cohort (91 published genomes with <5% coverage, 5,004–56,693 called 1240k sites; 73 regional Western Eurasian LD reference). PLINK was run at $r^2 = 0.45$ so that its panel matched the size of ldprio’s at $r^2 = 0.40$, in both modes and with the three coverage-tier lists. Values are the mean share of called sites kept across the 91 genomes and the share kept by the sparsest genome (5,004 called sites).

| Scenario | Method | $r^2$ | Panel (SNPs) | Mean share | Sparsest |
| --- | --- | ---: | ---: | ---: | ---: |
| 91 Southern Arc (<5%) | ldprio | 0.40 | 246,350 | 36.9% | 67.9% |
| 91 Southern Arc (<5%) | PLINK | 0.45 | 245,933 | 22.1% | 21.6% |
| 91 Southern Arc (<5%) | PLINK preferred | 0.45 | 245,960 | 25.7% | 26.1% |
| 91 Southern Arc (<5%) | PLINK preferred, sparsest 25% | 0.45 | 247,333 | 31.5% | 55.0% |
| 91 Southern Arc (<5%) | PLINK preferred, sparsest 50% | 0.45 | 247,315 | 31.2% | 38.2% |
| 91 Southern Arc (<5%) | PLINK preferred, sparsest 75% | 0.45 | 246,609 | 28.3% | 29.9% |

**Table S4:** Downsampling results by coverage level, with the 20 downsampled individuals of one level nominated together. Each row summarises 60 downsampled individuals (20 individuals × 3 replicates). The Human Origins rows use the same downsampled individuals restricted to Human Origins sites, so they carry fewer called sites. PLINK, PLINK preferred and ldprio give the mean share of each individual’s called sites kept; the last two columns give ldprio’s sites kept divided by each PLINK mode’s, as the mean and range across the 60 downsampled individuals.

| Panel | Called sites, mean (range) | PLINK | PLINK preferred | ldprio | ldprio vs PLINK | ldprio vs preferred |
| --- | --- | ---: | ---: | ---: | ---: | ---: |
| 1240k | 5,000 | 28.9% | 70.7% | 72.2% | 2.50× (2.38–2.67) | 1.02× (0.98–1.05) |
| 1240k | 15,000 | 28.8% | 54.7% | 59.9% | 2.08× (2.01–2.16) | 1.09× (1.07–1.12) |
| 1240k | 30,000 | 28.8% | 44.3% | 52.5% | 1.82× (1.77–1.88) | 1.19× (1.17–1.21) |
| 1240k | 60,000 | 28.8% | 35.8% | 46.5% | 1.62× (1.59–1.64) | 1.30× (1.28–1.32) |
| 1240k | 120,000 | 28.8% | 30.7% | 42.1% | 1.46× (1.44–1.49) | 1.37× (1.35–1.39) |
| Human Origins | 2,650 (2,518–2,798) | 36.1% | 72.6% | 73.5% | 2.04× (1.78–2.31) | 1.01× (0.92–1.13) |
| Human Origins | 7,959 (7,677–8,495) | 36.2% | 60.2% | 63.7% | 1.76× (1.54–1.91) | 1.06× (0.92–1.14) |
| Human Origins | 15,906 (15,313–16,858) | 36.1% | 51.1% | 57.3% | 1.59× (1.40–1.73) | 1.12× (1.00–1.23) |
| Human Origins | 31,802 (30,827–33,525) | 36.1% | 43.0% | 51.9% | 1.44× (1.29–1.55) | 1.21× (1.08–1.30) |
| Human Origins | 63,620 (61,557–67,181) | 36.1% | 38.0% | 47.8% | 1.33× (1.24–1.38) | 1.26× (1.18–1.31) |

**Table S5:** Mixed-coverage downsampling, 1240k sites: all 100 downsampled individuals of a replicate (20 at each of five coverage levels) nominated together. Each row gives the mean share of called sites kept at that level (60 downsampled individuals: $20 \times 3$ replicates) under standard PLINK, PLINK preferring SNPs called in any downsampled individual or only in those at or below a coverage level, and ldprio. The last row gives the mean number of sites kept per individual across all 300 downsamples.

| Called sites per individual | PLINK | Preferred: all | Preferred: ≤60k | Preferred: ≤30k | Preferred: ≤15k | Preferred: ≤5k | ldprio |
| --- | --- | --- | --- | --- | --- | --- | --- |
| 5,000 | 28.9% | 29.1% | 31.4% | 37.9% | 50.3% | 70.7% | 72.2% |
| 15,000 | 28.8% | 29.1% | 31.3% | 37.9% | 50.3% | 29.1% | 49.0% |
| 30,000 | 28.8% | 29.1% | 31.4% | 37.9% | 29.4% | 29.2% | 38.2% |
| 60,000 | 28.8% | 29.1% | 31.4% | 29.2% | 29.3% | 29.1% | 33.9% |
| 120,000 | 28.8% | 29.1% | 29.0% | 29.3% | 29.3% | 29.1% | 32.6% |
| **Sites kept per individual (mean)** | **13,247** | **13,382** | **13,866** | **14,321** | **14,330** | **13,808** | **16,385** |

**Table S6:** The six Natufians nominated alone: share of each one’s called sites kept by standard PLINK pruning, PLINK with --indep-preferred (every SNP called in at least one Natufian) and ldprio, on the 1240k sites and on the Human Origins (HO) sites of the same dataset (1240k values shown in Figure 1C). LD reference: the 292 worldwide genomes. Called sites on HO: 6,879–65,350.

| Sample | Called sites (1240k) | 1240k PLINK | 1240k preferred | 1240k ldprio | HO PLINK | HO preferred | HO ldprio |
|---|---:|---:|---:|---:|---:|---:|---:|
| I1687_d | 12,883 | 30.0% | 60.2% | 84.8% | 36.0% | 64.6% | 82.4% |
| I1685_d | 15,262 | 30.3% | 60.2% | 79.2% | 36.9% | 63.9% | 78.0% |
| I0861_d | 16,613 | 30.2% | 60.2% | 75.3% | 36.7% | 64.2% | 75.6% |
| I1069_published | 26,699 | 29.1% | 60.3% | 69.2% | 36.2% | 64.3% | 70.8% |
| I1690_published | 29,423 | 29.5% | 60.2% | 64.6% | 36.3% | 63.7% | 67.1% |
| I1072_d | 122,713 | 30.0% | 60.1% | 55.2% | 36.5% | 63.9% | 59.6% |
| **Mean** | | **29.9%** | **60.2%** | **71.4%** | **36.4%** | **64.1%** | **72.3%** |

**Table S7:** Downstream self-referenced unsupervised ADMIXTURE projection validation across three levels of population differentiation at 5,000, 10,000, 20,000, and 40,000 called sites (four rotated mixed-coverage replicates, pseudo-haploidised): Global (K = 9; 172 HGDP reference samples from AADR v54.1 Human Origins across nine populations, 486,182 QC SNPs, 64.8% preferred-list saturation, 32 test genomes, unthinned floor 1.44% TVD, mean reference shift 0.10% TVD), Regional West/South-Central Eurasia (K = 4; 90 HGDP reference samples from AADR v54.1 Human Origins across Sardinian, Russian, BedouinB, Brahui, $F_{ST}$ = 0.020–0.043, 442,023 QC SNPs, 47.9% preferred-list saturation, 20 test genomes, floor 1.13% TVD, reference shift 0.15%), and Sub-regional East Asia (K = 3; 120 unrelated 1000 Genomes .DG reference samples from AADR v66.2M restricted to Human Origins sites across CHB, JPT, CDX, $F_{ST}$ = 0.0069–0.0173, 398,260 QC SNPs, 56.3% preferred-list saturation, 24 held-out test genomes, floor 1.17% TVD, reference shift 0.39%). Reference allele frequencies were learned unsupervised on each pruning method’s reference samples and held fixed (-P) when projecting both downsampled and full-coverage diploid test genomes onto that method’s own .P matrix. Values show mean kept LD-pruned SNPs and mean (median) TVD. Per-tier p-values are two-sided paired Wilcoxon signed-rank tests shown as raw [Holm-adjusted across 4 tiers]; ≤10,000 and All tiers rows test per-genome means. At 40,000 sites, paired 95% CIs for (ldprio − PLINK preferred) all span zero: Global +0.28% [−0.36%, +0.93%], Regional −0.25% [−1.20%, +0.70%], and East Asia −0.15% [−1.47%, +1.18%].

| Scale and Tier | PLINK SNPs | Preferred SNPs | ldprio SNPs | PLINK TVD | Preferred TVD | ldprio TVD | Wilcoxon p (vs PLINK / Preferred) |
| --- | ---: | ---: | ---: | ---: | ---: | ---: | ---: |
| Global K=9: 5,000 (n = 32) | 1,635 | 2,006 (+22.7%) | 3,654 (+123.5%) | 16.19% (16.43%) | 15.25% (14.66%) | 11.96% (11.88%) | 6.0e-6 [2.4e-5] / 1.3e-4 [5.4e-4] |
| Global K=9: 10,000 (n = 32) | 3,271 | 3,998 (+22.2%) | 5,717 (+74.8%) | 13.78% (12.38%) | 12.68% (12.09%) | 11.14% (11.21%) | 0.0047 [0.014] / 0.032 [0.097] |
| Global K=9: 20,000 (n = 32) | 6,547 | 7,990 (+22.0%) | 9,135 (+39.5%) | 8.94% (8.64%) | 8.66% (7.75%) | 7.70% (7.30%) | 0.014 [0.028] / 0.087 [0.174] |
| Global K=9: 40,000 (n = 32) | 13,115 | 16,019 (+22.1%) | 15,595 (+18.9%) | 7.24% (7.13%) | 6.56% (6.14%) | 6.84% (6.28%) | 0.360 [0.360] / 0.190 [0.190] |
| Global K=9: ≤10,000 (n = 32) | 2,453 | 3,002 (+22.4%) | 4,685 (+91.0%) | 14.98% (14.54%) | 13.97% (14.51%) | 11.55% (11.56%) | 2.5e-7 / 3.3e-4 |
| **Global K=9: All tiers (n = 32)** | **6,142** | **7,503 (+22.2%)** | **8,525 (+38.8%)** | **11.54% (11.76%)** | **10.79% (11.00%)** | **9.41% (9.68%)** | **5.1e-8 / 7.7e-6** |
| Reg. W/SC K=4: 5,000 (n = 20) | 1,298 | 1,863 (+43.6%) | 3,392 (+161.3%) | 13.82% (12.84%) | 10.85% (10.67%) | 9.16% (9.05%) | 0.0032 [0.013] / 0.114 [0.456] |
| Reg. W/SC K=4: 10,000 (n = 20) | 2,613 | 3,745 (+43.3%) | 5,454 (+108.7%) | 11.63% (10.33%) | 9.73% (9.74%) | 8.79% (9.34%) | 0.030 [0.089] / 0.154 [0.461] |
| Reg. W/SC K=4: 20,000 (n = 20) | 5,202 | 7,471 (+43.6%) | 8,524 (+63.9%) | 8.58% (9.01%) | 7.18% (7.55%) | 7.23% (7.55%) | 0.277 [0.277] / 0.869 [0.950] |
| Reg. W/SC K=4: 40,000 (n = 20) | 10,446 | 14,931 (+42.9%) | 13,814 (+32.2%) | 6.39% (6.64%) | 5.22% (4.97%) | 4.97% (3.92%) | 0.058 [0.117] / 0.475 [0.950] |
| Reg. W/SC K=4: ≤10,000 (n = 20) | 1,955 | 2,804 (+43.4%) | 4,423 (+126.2%) | 12.73% (11.90%) | 10.29% (10.02%) | 8.97% (9.20%) | 1.3e-4 / 0.097 |
| **Reg. W/SC K=4: All tiers (n = 20)** | **4,890** | **7,002 (+43.2%)** | **7,796 (+59.4%)** | **10.11% (10.16%)** | **8.25% (8.42%)** | **7.54% (7.29%)** | **3.6e-5 / 0.053** |
| Sub-reg. EAS K=3: 5,000 (n = 24) | 1,121 | 1,530 (+36.5%) | 3,103 (+176.8%) | 18.49% (15.36%) | 13.89% (13.62%) | 10.51% (10.27%) | 9.1e-5 [3.6e-4] / 0.025 [0.099] |
| Sub-reg. EAS K=3: 10,000 (n = 24) | 2,254 | 3,055 (+35.5%) | 4,726 (+109.7%) | 12.73% (12.71%) | 9.14% (7.89%) | 7.28% (7.16%) | 1.8e-4 [5.3e-4] / 0.084 [0.252] |
| Sub-reg. EAS K=3: 20,000 (n = 24) | 4,502 | 6,117 (+35.9%) | 7,128 (+58.3%) | 7.80% (7.44%) | 7.58% (7.34%) | 7.46% (6.91%) | 0.684 [0.719] / 0.966 [1.000] |
| Sub-reg. EAS K=3: 40,000 (n = 24) | 9,037 | 12,259 (+35.6%) | 11,570 (+28.0%) | 5.83% (3.96%) | 5.29% (5.49%) | 5.14% (3.52%) | 0.360 [0.719] / 0.833 [1.000] |
| Sub-reg. EAS K=3: ≤10,000 (n = 24) | 1,687 | 2,292 (+35.8%) | 3,915 (+132.0%) | 15.61% (14.98%) | 11.52% (11.22%) | 8.89% (9.16%) | 6.0e-7 / 0.0016 |
| **Sub-reg. EAS K=3: All tiers (n = 24)** | **4,229** | **5,740 (+35.7%)** | **6,632 (+56.8%)** | **11.21% (10.64%)** | **8.98% (8.73%)** | **7.60% (7.80%)** | **2.4e-7 / 0.0096** |

**Table S8:** Downstream single-run joint EIGENSOFT smartpca v18725 projection validation on AADR v66.2M (1,878,396 autosomal SNPs) across three levels of population differentiation at 5,000, 10,000, 20,000, and 40,000 called sites: Global (172 reference samples, 32 test genomes, 1,350,254 QC SNPs, unthinned pseudo-haploid floor 0.0091 SD), Regional West/South-Central Eurasia (90 reference samples, 20 test genomes, 1,225,869 QC SNPs, PC1–2 floor 0.0230 SD, also showing PC1–3), and Sub-regional East Asia (CHB, JPT, CDX; 120 reference samples, 24 test genomes, 1,114,807 QC SNPs, floor 0.0685 SD). For each pruning method and replicate, principal components were computed on the reference samples and both full-coverage diploid truth and downsampled test genomes were projected onto those axes in a single run (altnormstyle: NO, lsqproject: YES, newshrink: YES, numoutlieriter: 0), ensuring identical reference axes without Procrustes alignment. Values show mean kept LD-pruned SNPs and mean (median) Euclidean drift in reference SD units. Per-tier p-values are two-sided paired Wilcoxon signed-rank tests shown as raw [Holm-adjusted across 4 tiers]; $\leq$10,000 and All tiers rows test per-genome means (each genome counted once). At 40,000 sites, paired 95% CIs for (ldprio $-$ PLINK preferred) all span zero: Global $-0.000$ [$-0.010$, $+0.010$] SD, Regional PC1–2 $+0.017$ [$-0.020$, $+0.053$] SD, Regional PC1–3 $+0.045$ [$-0.003$, $+0.092$] SD, Sub-regional East Asia $+0.018$ [$-0.073$, $+0.109$] SD.

| Scale and Tier | PLINK SNPs | Preferred SNPs | ldprio SNPs | PLINK drift (SD) | Preferred drift (SD) | ldprio drift (SD) | Wilcoxon p [Holm] (vs PLINK / Pref) |
|---|---|---|---|---|---|---|---|
| Global PC1-2: 5,000 (n = 32) | 1,077 | 1,975 (+83.3%) | 3,546 (+229.2%) | 0.232 (0.219) | 0.153 (0.131) | 0.106 (0.097) | 1.6e-5 [6.4e-5] / 0.0028 [0.011] |
| Global PC1-2: 10,000 (n = 32) | 2,143 | 3,935 (+83.6%) | 5,749 (+168.2%) | 0.180 (0.143) | 0.130 (0.114) | 0.113 (0.116) | 0.0034 [0.0034] / 0.278 [0.834] |
| Global PC1-2: 20,000 (n = 32) | 4,282 | 7,855 (+83.4%) | 8,885 (+107.5%) | 0.119 (0.131) | 0.080 (0.065) | 0.075 (0.062) | 3.3e-4 [7.0e-4] / 0.818 [1.000] |
| Global PC1-2: 40,000 (n = 32) | 8,564 | 15,730 (+83.7%) | 13,689 (+59.9%) | 0.080 (0.077) | 0.048 (0.045) | 0.048 (0.044) | 2.3e-4 [7.0e-4] / 0.978 [1.000] |
| Global PC1-2: $\leq$10,000 (n = 32) | 1,610 | 2,955 (+83.5%) | 4,647 (+188.6%) | 0.206 (0.193) | 0.141 (0.132) | 0.109 (0.103) | 7.7e-6 / 0.0021 |
| **Global PC1-2: All tiers (n = 32)** | **4,017** | **7,374 (+83.6%)** | **7,967 (+98.4%)** | **0.153 (0.148)** | **0.103 (0.095)** | **0.085 (0.083)** | **7.9e-8 / 0.0032** |
| Reg. W/SC PC1-2: 5,000 (n = 20) | 825 | 1,893 (+129.6%) | 3,268 (+296.3%) | 0.617 (0.570) | 0.455 (0.411) | 0.293 (0.300) | 2.7e-5 [1.1e-4] / 0.0037 [0.015] |
| Reg. W/SC PC1-2: 10,000 (n = 20) | 1,644 | 3,762 (+128.9%) | 5,432 (+230.5%) | 0.440 (0.400) | 0.291 (0.282) | 0.233 (0.267) | 4.8e-4 [0.0014] / 0.189 [0.568] |
| Reg. W/SC PC1-2: 20,000 (n = 20) | 3,271 | 7,534 (+130.3%) | 8,492 (+159.6%) | 0.319 (0.280) | 0.189 (0.163) | 0.190 (0.187) | 0.0042 [0.0063] / 0.985 [1.000] |
| Reg. W/SC PC1-2: 40,000 (n = 20) | 6,545 | 15,031 (+129.7%) | 12,750 (+94.8%) | 0.243 (0.271) | 0.141 (0.154) | 0.157 (0.138) | 0.0032 [0.0063] / 0.812 [1.000] |
| Reg. W/SC PC1-2: $\leq$10,000 (n = 20) | 1,234 | 2,828 (+129.1%) | 4,350 (+252.5%) | 0.529 (0.490) | 0.373 (0.332) | 0.263 (0.259) | 1.9e-5 / 0.0032 |
| **Reg. W/SC PC1-2: All tiers (n = 20)** | **3,071** | **7,055 (+129.7%)** | **7,486 (+143.7%)** | **0.405 (0.379)** | **0.269 (0.257)** | **0.218 (0.221)** | **5.7e-6 / 0.024** |
| Reg. W/SC PC1-3: 5,000 (n = 20) | 825 | 1,893 (+129.6%) | 3,268 (+296.3%) | 1.144 (1.052) | 0.681 (0.736) | 0.466 (0.423) | 4.8e-5 [1.9e-4] / 0.0017 [0.0068] |
| Reg. W/SC PC1-3: 10,000 (n = 20) | 1,644 | 3,762 (+128.9%) | 5,432 (+230.5%) | 0.720 (0.724) | 0.446 (0.415) | 0.428 (0.349) | 7.1e-4 [0.0014] / 0.522 [1.000] |
| Reg. W/SC PC1-3: 20,000 (n = 20) | 3,271 | 7,534 (+130.3%) | 8,492 (+159.6%) | 0.466 (0.450) | 0.297 (0.248) | 0.292 (0.291) | 3.2e-4 [9.7e-4] / 0.841 [1.000] |
| Reg. W/SC PC1-3: 40,000 (n = 20) | 6,545 | 15,031 (+129.7%) | 12,750 (+94.8%) | 0.378 (0.367) | 0.233 (0.211) | 0.278 (0.260) | 8.5e-4 [0.0014] / 0.064 [0.191] |
| Reg. W/SC PC1-3: $\leq$10,000 (n = 20) | 1,234 | 2,828 (+129.1%) | 4,350 (+252.5%) | 0.932 (0.935) | 0.564 (0.571) | 0.447 (0.406) | 1.3e-5 / 0.0083 |
| **Reg. W/SC PC1-3: All tiers (n = 20)** | **3,071** | **7,055 (+129.7%)** | **7,486 (+143.7%)** | **0.677 (0.690)** | **0.415 (0.448)** | **0.366 (0.353)** | **9.5e-6 / 0.090** |
| Sub-reg. EAS PC1-2: 5,000 (n = 24) | 600 | 1,397 (+132.8%) | 2,770 (+361.7%) | 1.363 (1.175) | 1.097 (0.878) | 0.727 (0.538) | 0.0096 [0.029] / 0.0039 [0.016] |
| Sub-reg. EAS PC1-2: 10,000 (n = 24) | 1,206 | 2,810 (+133.1%) | 4,374 (+262.8%) | 1.353 (1.279) | 0.893 (0.691) | 0.594 (0.556) | 3.2e-4 [0.0013] / 0.0072 [0.022] |
| Sub-reg. EAS PC1-2: 20,000 (n = 24) | 2,415 | 5,635 (+133.4%) | 6,482 (+168.4%) | 0.891 (0.721) | 0.613 (0.563) | 0.530 (0.517) | 0.013 [0.029] / 0.136 [0.271] |
| Sub-reg. EAS PC1-2: 40,000 (n = 24) | 4,852 | 11,289 (+132.7%) | 9,368 (+93.1%) | 0.532 (0.390) | 0.380 (0.350) | 0.398 (0.342) | 0.229 [0.229] / 0.623 [0.623] |
| Sub-reg. EAS PC1-2: $\leq$10,000 (n = 24) | 903 | 2,103 (+133.0%) | 3,572 (+295.7%) | 1.358 (1.294) | 0.995 (0.877) | 0.660 (0.627) | 1.8e-4 / 7.6e-5 |
| **Sub-reg. EAS PC1-2: All tiers (n = 24)** | **2,268** | **5,283 (+132.9%)** | **5,748 (+153.4%)** | **1.035 (1.017)** | **0.746 (0.720)** | **0.562 (0.530)** | **3.9e-6 / 4.3e-4** |

**Table S9:** Residual linkage disequilibrium within 1 Mb across all 11 pruned benchmark panels (Southern Arc 1240k, five AADR 2M cohorts, and five Human Origins cohorts). For each pruned panel, SNP pairs with $r^2 > 0.4$ within 1 Mb were counted on the same LD reference genomes (plink2 --r2-unphased --ld-window-kb 1000 --ld-window-r2 0.4) and stratified by physical distance (≤300 kb vs 300 kb–1 Mb) and MHC overlap (chr6:25–35 Mb), alongside a 1 Mb physical-window PLINK control (--indep-pairwise 1000kb 1 0.4; Southern Arc also includes the panel-size-matched PLINK $r^2 = 0.45$ control) and mean called sites kept per nominated low-coverage genome (all nominated / 5,000-site tier; from the first downsampling replicate for the 2M cohorts, whereas Table S8 averages all four replicates).

| Dataset | Method | Pruned SNPs | Pairs >0.4 (≤1 Mb) | ≤300 kb | 300 kb–1 Mb | MHC | Mean kept (all / 5k) |
|---|---|---|---|---|---|---|---|
| Southern Arc (1240k) | PLINK | 218,612 | 632 | 79 | 553 | 161 | 4,851 / — |
| Southern Arc (1240k) | PLINK ($r^2$=0.45) | 245,933 | 25,531 | 24,505 | 1,026 | 386 | 5,445 / — |
| Southern Arc (1240k) | PLINK preferred | 218,942 | 584 | 79 | 505 | 144 | 5,695 / — |
| Southern Arc (1240k) | ldprio | 246,350 | 7 | 2 | 5 | 0 | 7,707 / — |
| Southern Arc (1240k) | PLINK (1 Mb) | 225,110 | 5 | 5 | 0 | 0 | 4,992 / — |
| Global (2M) | PLINK | 372,943 | 10,086 | 1,087 | 8,999 | 619 | 4,026 / 1,070 |
| Global (2M) | PLINK preferred | 376,352 | 10,261 | 1,094 | 9,167 | 639 | 7,381 / 1,967 |
| Global (2M) | ldprio | 406,236 | 1,215 | 0 | 1,215 | 15 | 7,966 / 3,555 |
| Global (2M) | PLINK (1 Mb) | 372,715 | 0 | 0 | 0 | 0 | 4,020 / 1,069 |
| Reg. W/SC (2M) | PLINK | 285,247 | 4,324 | 792 | 3,532 | 869 | 3,074 / 823 |
| Reg. W/SC (2M) | PLINK preferred | 287,263 | 4,569 | 831 | 3,738 | 932 | 7,062 / 1,912 |
| Reg. W/SC (2M) | ldprio | 313,808 | 132 | 0 | 132 | 9 | 7,496 / 3,290 |
| Reg. W/SC (2M) | PLINK (1 Mb) | 288,748 | 6 | 6 | 0 | 0 | 3,112 / 830 |
| East Asia 120 (2M) | PLINK | 220,239 | 780 | 339 | 441 | 595 | 2,282 / 598 |
| East Asia 120 (2M) | PLINK preferred | 221,924 | 743 | 292 | 451 | 543 | 5,291 / 1,406 |
| East Asia 120 (2M) | ldprio | 245,981 | 2 | 0 | 2 | 0 | 5,757 / 2,771 |
| East Asia 120 (2M) | PLINK (1 Mb) | 225,896 | 1 | 1 | 0 | 0 | 2,342 / 614 |
| NW Europe (2M) | PLINK | 262,346 | 742 | 364 | 378 | 506 | 4,170 / 1,122 |
| NW Europe (2M) | PLINK preferred | 264,294 | 785 | 368 | 417 | 531 | 9,096 / 2,447 |
| NW Europe (2M) | ldprio | 292,654 | 0 | 0 | 0 | 0 | 9,847 / 4,558 |
| NW Europe (2M) | PLINK (1 Mb) | 268,526 | 0 | 0 | 0 | 0 | 4,267 / 1,147 |
| East Asia 374 (2M) | PLINK | 227,245 | 520 | 296 | 224 | 472 | 3,777 / 1,016 |
| East Asia 374 (2M) | PLINK preferred | 229,482 | 493 | 274 | 219 | 450 | 8,440 / 2,277 |
| East Asia 374 (2M) | ldprio | 253,189 | 0 | 0 | 0 | 0 | 9,209 / 4,488 |
| East Asia 374 (2M) | PLINK (1 Mb) | 233,058 | 0 | 0 | 0 | 0 | 3,874 / 1,044 |
| Global (HO) | PLINK | 188,744 | 367 | 0 | 367 | 4 | 6,550 / 1,758 |
| Global (HO) | PLINK preferred | 189,686 | 371 | 0 | 371 | 3 | 7,833 / 2,103 |
| Global (HO) | ldprio | 200,395 | 1 | 0 | 1 | 0 | 8,946 / 3,815 |
| Global (HO) | PLINK (1 Mb) | 192,335 | 0 | 0 | 0 | 0 | 6,681 / 1,788 |
| Reg. W/SC (HO) | PLINK | 150,959 | 65 | 1 | 64 | 2 | 5,245 / 1,380 |
| Reg. W/SC (HO) | PLINK preferred | 151,806 | 58 | 1 | 57 | 1 | 7,268 / 1,918 |
| Reg. W/SC (HO) | ldprio | 161,551 | 0 | 0 | 0 | 0 | 8,161 / 3,547 |
| Reg. W/SC (HO) | PLINK (1 Mb) | 154,176 | 0 | 0 | 0 | 0 | 5,358 / 1,419 |
| East Asia 120 (HO) | PLINK | 125,611 | 11 | 1 | 10 | 7 | 4,213 / 1,134 |
| East Asia 120 (HO) | PLINK preferred | 126,328 | 10 | 1 | 9 | 5 | 5,738 / 1,534 |
| East Asia 120 (HO) | ldprio | 135,371 | 0 | 0 | 0 | 0 | 6,619 / 3,137 |
| East Asia 120 (HO) | PLINK (1 Mb) | 128,476 | 1 | 1 | 0 | 0 | 4,310 / 1,158 |
| NW Europe (HO) | PLINK | 139,188 | 0 | 0 | 0 | 0 | 6,351 / 1,668 |
| NW Europe (HO) | PLINK preferred | 140,051 | 0 | 0 | 0 | 0 | 8,751 / 2,320 |
| NW Europe (HO) | ldprio | 149,768 | 0 | 0 | 0 | 0 | 9,951 / 4,436 |
| NW Europe (HO) | PLINK (1 Mb) | 142,189 | 0 | 0 | 0 | 0 | 6,489 / 1,700 |
| East Asia 374 (HO) | PLINK | 127,843 | 3 | 0 | 3 | 3 | 5,996 / 1,595 |
| East Asia 374 (HO) | PLINK preferred | 128,738 | 1 | 0 | 1 | 1 | 8,310 / 2,215 |
| East Asia 374 (HO) | ldprio | 137,477 | 0 | 0 | 0 | 0 | 9,506 / 4,374 |
| East Asia 374 (HO) | PLINK (1 Mb) | 130,567 | 0 | 0 | 0 | 0 | 6,132 / 1,629 |
